# Ephaptic coupling can change neural gain in the visual cortex

**DOI:** 10.64898/2026.12.27.776948

**Authors:** Dimitris A. Pinotsis

## Abstract

Evidence from invasive and non-invasive brain stimulation studies suggests that electric fields can modulate neural activity and behavioral performance in cognitive tasks. Weak electric fields have been found to influence brain dynamics like subthreshold oscillations and spike timing. tACS, TMS and similar techniques have been shown to improve sensory discrimination, alter perceptual outcomes and working memory function. The presence of external electric fields seems to help synchronisation and neural population entrainment. Here we ask whether endogenous electric fields might also affect neural gain and excitability. We analyzed LFP data from the monkey visual cortex during passive fixation on a grating stimulus with varying contrast. We constructed a model that jointly characterises the extracellular electric field in the vicinity of a cortical patch and the neural activity that gives rise to this field. We found some evidence that endogenous fields can change neural gain. We observed a monotonic increase in the coupling between neural activity and the extracellular electric field with increasing contrast. Furthermore, ephaptic coupling strength exhibited distinct relationships with neural gain, suggesting that field–neuron interactions may be linked to the regulation of neural responsiveness. These findings are consistent with a potential role for ephaptic coupling in sensory processing. Rather than merely reflecting nonspecific changes in neural excitability, endogenous electric fields may optimize neural gain to achieve homeostasis in accord with the cytoelectric coupling hypothesis.

## Introduction

Invasive and non-invasive brain stimulation studies (Moore and Armstrong 2003; Huang et al. 2005; Bhattacharyya et al. 2013; Krause et al. 2019) have found that externally applied electric fields affect neural excitability and sensory processing. Electrical stimulation has been shown to improve discrimination (Laczó et al. 2012) and promote plasticity (Fritsch et al. 2010). Many neurons spend substantial periods with their membrane potentials fluctuating near spike threshold, effectively “teetering” on the edge of spiking (Shifman and Lewis 2019; Pinotsis and Miller 2026). Thus, the presence of electric fields seems to help synchronisation (Reato et al. 2010) and neural population entrainment (Ozen et al. 2010; Helfrich et al. 2014). It also alters reward guided learning (Knudsen and Wallis 2020) and improves cognitive function (Widge et al. 2019). Here, we consider if there are similar effects resulting from endogenous as opposed to external electric fields. We ask whether endogenous electric fields might change neural gain and modulate subthreshold activity and spiking (Francis et al. 2003; Fröhlich and McCormick 2010).

To test this hypothesis, we used a combined model that describes both the extracellular electric field close to the cortical patch (near—field) and its source, the local field potentials (LFPs) on the patch that generates the field. If true, this hypothesis could have implications for mental health treatment. Properly devised electric field manipulations could change spike timing and effectively the plasticity of brain circuits. Ephaptic and cytoelectric coupling effects, extending across populations of neurons could potentially change the balance between excitation and inhibition (E/I balance) (Rodriguez-Sanchez et al. 2026). This would pave the way for using stimulation to reshape dysfunctional neural circuits in conditions where precise regulation of neural gain is important, including depression, autism, and schizophrenia (Rosenberg et al. 2015; Kinjo et al. 2021; Rodriguez-Sanchez et al. 2025).

Below, we test this hypothesis using data from a visual perception task. We ask whether the link between neural gain and ephaptic coupling strength changes when cortical input is modulated. This hypothesis is also motivated by synergetics, a theory of complex systems (Pinotsis and Miller 2023): collective patterns emerge from microscopic interactions, and, in turn, constrain the behavior of their constituent elements. Applied to the brain this suggests that neurons are coupled to the emergent electric field and brain waves that guide them. We show below that this coupling implies a line attractor in the system’s phase space controlled by contrast. Although ephaptic coupling strength cannot be measured directly, it can be estimated using Granger causality as described in (Pinotsis and Miller 2023; Pinotsis et al. 2026). Our hypothesis is motivated by cytoelectric coupling (Pinotsis et al. 2023). This suggests electric fields turn around and guide neurons (Fröhlich and McCormick 2010; Anastassiou and Koch 2015; Hunt and MacIver 2026) and the cytoskeleton along low dimensional manifolds to support homeostasis and achieve efficient information processing. It exploits ephaptic effects on synaptic plasticity (Ye and Steiger 2015; Kronberg et al. 2017), spike-response latencies (Schmidt et al. 2021) and cytoskeletal proteins (Chafai et al. 2020) even in the absence of synaptic connections (Han et al. 2018).

This paper comprises the following sections. In *Methods*, we present some technical details about statistical and mathematical tools used in Results and a mathematical motivation for a link between ephaptic interactions and neural gain following from synergetics. In *Results*, we characterize the stability of neural and field states during different levels of sensory drive. We also examine the role of ephaptic interactions in shaping the gain of neural responses and consider the link between the two as sensory drive changes. These findings are discussed in greater detail in the *Discussion*.

## Methods

### Task and Experimental Setup

We reanalysed data published in (Murty et al. 2018). The experiment used a visual fixation task. Macaque monkeys were seated with their heads fixed and viewed visual stimuli on a gamma-corrected 100 Hz LCD monitor while maintaining fixation near a small central spot. Each trial began with a fixation period, followed by a 1 s blank interval. Visual stimuli were then presented for 800 ms each, separated by 700 ms intervals. Monkeys received a juice reward when they successfully maintained fixation throughout the trial. The visual stimuli consisted of sinusoidal luminance gratings, presented either across the full screen or as circular patches. Contrast was varied from 0% to 100% across nine levels. We analysed 500-ms epochs during visual fixation from previously published LFP recordings (Murty et al., 2018). Data were acquired from the right primary visual cortex (V1) using a 10 × 10 Utah array comprising 96 active platinum electrodes, each 1 mm in length, with an interelectrode spacing of 400 μm. The arrays were implanted approximately 15 mm rostral to the occipital ridge and 15 mm lateral to the midline. Recordings were obtained using a 128-channel Blackrock Cerebus acquisition system. LFP signals were bandpass-filtered between 0.3 and 500 Hz and digitised at a sampling rate of 2 kHz with 16-bit resolution. Following electrode selection in the original study, 39 electrodes provided usable LFP signals. All the animal experiments were performed in compliance with the guidelines approved by the Institutional Animal Ethics Committee (IAEC) of the Indian Institute of Science and the Committee for the Purpose of Control and Supervision of Experiments on Animals (CPCSEA).

### Stability measures

We used Lyapunov exponents to provide a measure of the stability of neural activity and emerging electric fields how this was affected following brain stimulation. We estimated the largest Lyapunov exponent from the recorded LFP signals and predictions of the electric field using the bidomain model(Pinotsis and Miller 2022). We used z-scored data to improve nearest neighbour reconstruction. Linear rescaling does not alter divergence rates. A positive exponent indicates that initially similar trajectories diverge and describes unstable activity while a negative exponent describes return to a stable state or periodic orbit. We first reconstructed the phase space of z-scored brain signals *[x(t),x(t+τ),x(t+2τ),…,x(t+(m−1)τ)]*, using delay-coordinate embedding(Takens 2006), where *τ* denotes the delay parameter and *m* is the embedding dimension such that the mutual information between delayed coordinates and the original time series is minimized and points that appear close in an *m*-dimensional embedding space do not separate substantially when the dimensionality is increased to *m+*1; the attractor has been adequately unfolded. Following phase-space reconstruction, we computed the local Lyapunov exponent by identifying neighbouring trajectories and tracking the temporal evolution of the distances between them. See (Pinotsis et al. 2026) for more details.

### Ephaptic coupling strength

To estimate ephaptic coupling strength, we used a variant of Granger causality (GC), termed *spatial GC,* introduced in (Pinotsis and Miller 2023). Similarly to classical GC, this assesses whether knowledge of a value of a variable (A) improves the prediction of another variable (B), beyond what can be predicted from B only. If including A improves prediction of B, information is inferred to flow from A to B. Classical GC relies on covariance functions that quantify the statistical dependence of a time series on itself or on another time series across a specified number of time lags. This formulation therefore assumes that interactions unfold over finite time intervals, consistent with information propagating at a finite speed from A to B. Such an approach is well suited to processes that evolve over measurable temporal scales, such as communication between brain regions, for which GC has traditionally been applied (Barnett and Seth 2014).

Here and in previous work (Pinotsis and Miller 2023; Pinotsis and Miller 2026), we considered electric fields that propagate 5,000 times faster than synaptic activity (Ruffini et al. 2020). The variables A and B are neural activity (LFPs) and emergent electric fields predicted by the bidomain model, see below. This is different from delayed synaptic interactions considered in classical GC and are almost instantaneous. Such interactions can be assessed based on spatial snapshots of the data when time is fixed. Spatial GC thus asks whether knowledge of the electric field at one spatial location improved the prediction of local field potentials (LFPs) at a neighboring, unmeasured location and vice versa. Based on Barnett and Seth (2014), an *F*-test was used to quantify the strength of these directional interactions and the resulting *F*-statistic is the *ephaptic coupling (EC) strength,* see (Pinotsis and Miller 2023) for details.

### Neural gain

Neural gain is an aggregate weight parameter similar to usual connection weights in neural networks. Its mathematical derivation is included below, see Equation (3). It describes how strongly a local population of neurons from which an LFP electrode measures, amplifies or attenuates its incoming signals. To obtain neural gain, we train a neural field model with LFP data. LFP fluctuations provide an indirect proxy for collective subthreshold membrane potential dynamics, reflecting the coordinated synaptic activity of the underlying neuronal population (Haider et al. 2006; Okun et al. 2010; Mazzoni et al. 2015). The representation of population-level neural activity in terms of average membrane potential fluctuations is consistent with established neural mass modelling frameworks, including dynamic causal modelling (DCM), in which measured extracellular potentials are typically modelled as weighted linear projections of the underlying population membrane potentials (Kiebel et al. 2008; Moran et al. 2013; Pinotsis et al. 2014; Pereira et al. 2021). To derive the neural gain parameter, we follow (Pinotsis and Miller 2022), and consider a neural network model describing responses on a cortical patch of manifold *M_A_* under an LFP electrode, whose neurons receive input from neurons located on a patch *M_B_*. Average membrane potential fluctuations can be described by a neural field model (Wilson and Cowan 1972)

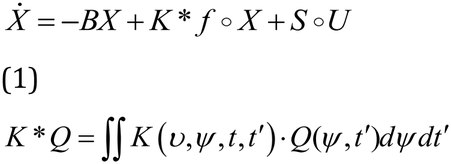

where *X* (*u*,*t*) is the membrane potential ofof a neural population occupying a location *υ* comprises three terms; the first is a simple decay, the second is due to presynaptic inputs from other parts of the cortical manifold and the final part is due to external inputs *U*, that is, endogenous neural noise. Here, *S*: ℝ*^n^*→ℝ*^n^* maps exogenous inputs to depolarization. Also, 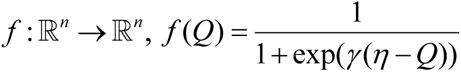 is a vector-valued transfer function that describes the mapping from postsynaptic potentials to average firing rate (Lipschitz continuous to guarantee local existence) of the population around point *υ* ∈*W*. Here, *γ* is synaptic gain and *η* is the postsynaptic potential at which the half of the maximum firing rate is achieved, see e.g. (Pinotsis et al. 2012) for more details.

In (Pinotsis et al. 2017), we started from Equations (1) and using linear stability analysis (Jirsa and Haken 1996; Robinson et al. 1997; Coombes and Owen 2004) we obtained the following

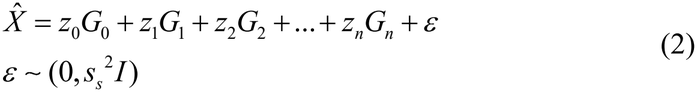

where 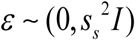 and

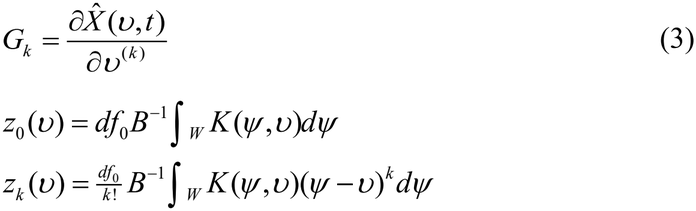

We called *G_k_* the *principal axes* and *z_k_ connectivity components—*resembling standard PCA terminology, where the principal axes contained temporal information, while the connectivity components contained spatial information. The first connectivity component *z_0_*, given by the second line in Equation (3), describes the sum of all connectivity weights that target the electrode and the neural population from which we record LFPs. It describes how the signal is amplified or attenuated when it propagates between electrodes. Thus, we use it to describe neural gain. The connectivity weights are similar to weight parameters in neural networks. They describe connection strength between electrodes (recording sites) within a cortical patch. Mathematically, they are the entries of the connectivity matrix *K* that multiplies input signal from other electrodes (second term in the right hand side of Equation 1).

In brief, the connectivity component *z*_0_ describes the sum of all incoming connectivity weights to the electrode and the neural population from which LFPs are recorded. These capture the factors with which inputs are amplified. Large positive weights of connections targeting a certain electrode implies that large LFP responses would be expected from that electrode. Thus, we use the connectivity component to characterize the neural gain associated with the population from which that electrode records.

### Cytoelectric coupling suggests that the electric field can modulate neural gain

Below, we include some theoretical arguments that motivate the main hypothesis tested in *Results*: that the link between neural gain and ephaptic coupling changes as contrast changes. In other words, our earlier theoretical work suggests that contrast increases change the input to a neural population from which we measure LFPs. In turn, input changes may change how electric fields affect neural gain. This is based on our earlier results on ephaptic (Pinotsis and Miller 2023; Pinotsis et al. 2026) and cytoelectric (Pinotsis et al. 2023) coupling summarized below.

The cytoelectric coupling hypothesis suggests that neurons and the cytoskeleton produce electric fields that turn around and influence neurons to achieve efficient information processing and attractor states. It follows from applying synergetics to brain dynamics (Pinotsis and Miller 2023). Synergetics, a theory of complex systems, suggests that microscopic interactions among a system’s individual elements give rise to collective patterns, called order parameters, that turn around and constrain them. Applied to the brain, it implies that cognition depends not only on local neuronal spiking and synaptic interactions but also on the collective electrical patterns emerging from neuronal activity like electric fields and brain waves that form attractor states. Attractors serve as operating points underlying homeostasis: different parts of the cytoskeleton work synergistically exchanging electrical, potential and chemical energy as neural population activity moves between attractors. Mathematically, the existence of an attractor state follows from the contraction mapping theorem (Agarwal et al. 2001). Below, we study transitions between attractors for different contrast levels (e.g. from 12.5% to 25%). Following up on (Pinotsis and Miller 2023), we describe how changes in electrical energy lead to attractor shifts. The arguments in this section are mathematical. The goal is to motivate hypotheses that are tested using real data in *Results*.

First, consider 12.5% contrast. Mathematically, an attractor state in a neural population, Φ_0*n*_ (Ξ, *X_E_*), characterizes some stable pattern toward which the population activity *X_E_* producing an electrical energy Ξ measured in the form of LFP amplitudes, tends to evolve and remain (with stationary mean rate and dispersion for the excitatory population e.g. pyramidal cells). The electric field produced by the neural population can be described by the bidomain model (Pinotsis and Miller 2023)

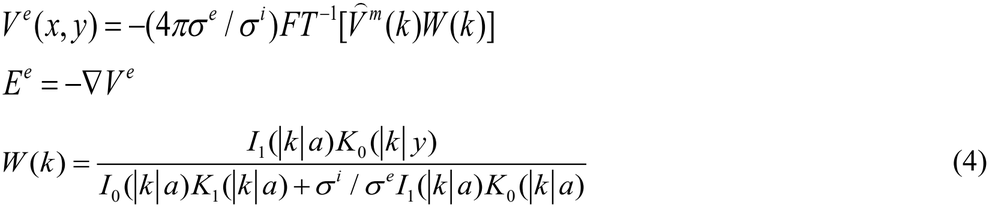

where *V^e^* is the extracellular potential at a point *P*(*x*, *y*) in the extracellular space (where LFPs are measured). This is given in terms of the Fourier Transform 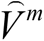 of the transmembrane potential *V^m^*, *σ ^l^*, *l* = {*e*,*i*}, are the extra- and intra-cellular space conductivities and *I*_0_ (*y*), *I*_1_ (*y*), *K*_0_ (*y*), *K*_1_(*y*) are modified Bessel functions of the first and second kind (Abramowitz et al. 1988).

Note that because of cylindrical symmetry the functions appearing in the second line of Equation (4) do not depend on *x*. They just depend on *y* and the ones appearing in the denominator are evaluated for *y* equal to the radius of the grey cylinder, *y=a* (the cylinder separating intracellular and extracellular space, like a membrane, see Figure 1B). The bidomain model assumes that the dendrites of cortical pyramidal neurons within a neural ensemble are approximately aligned in parallel. Despite the complex branching geometry of individual dendritic trees, this spatial symmetry allows them to be approximated as cylindrical fibers (Rall 1998), similarly to the current dipole (Schimpf et al. 2002) approximation. In other words, the model assumes that pyramidal neurons are aligned such that their apical dendrites are parallel to the resulting electric field. Also, it assumes that they receive synchronous synaptic input (Pinotsis and Miller 2022). Under these assumptions, the extracellular space surrounding each pyramidal neuron is represented by a cylindrical fiber (small blue cylinders in Figure 1A). By applying the superposition principle of electromagnetism, the contributions of these individual extracellular domains can be combined into a unified extracellular domain representing the entire neural ensemble.

**Figure 1.**
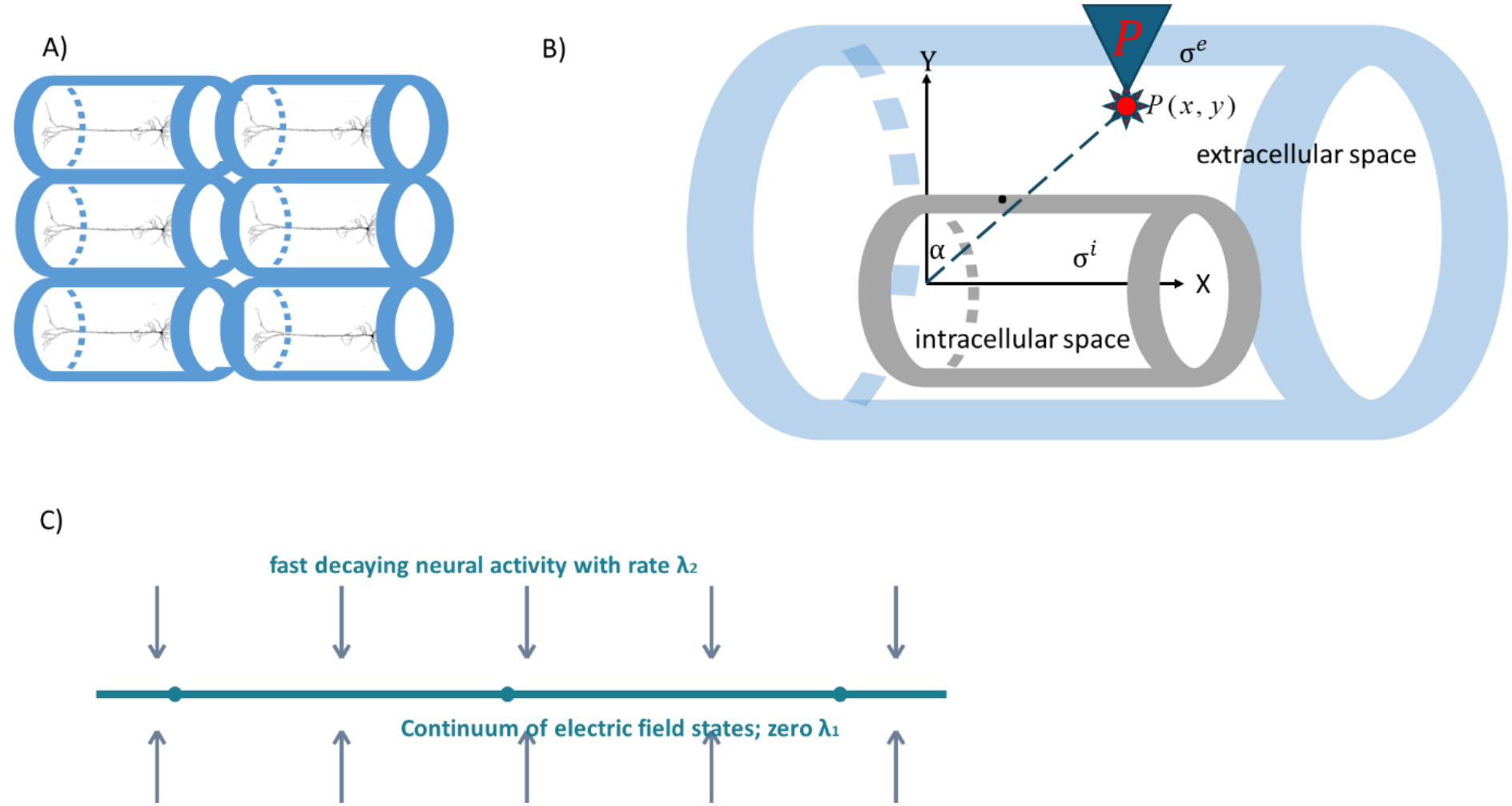
**A.** Extracellular space around each neuron within the ensemble (blue cylindrical fibers). **B.** Bidomain model for the electric field generated by a cylindrical fiber in a conductor. The extracellular and intracellular space are depicted by blue and grey cylindrical fibers (see text for the meaning of various symbols) **C.** A line attractor: the electric field forms a continuous line of stable states for different values of cortical input (contrast level). Arrows indicate trajectories of fast decaying neural activity converging toward the attractor following sensory perturbations. Dynamics are stable in directions perpendicular to the attractor and neutrally stable along it, allowing the neural ensemble to maintain a continuum of electric energy states.

Accordingly, the individual cylindrical fibers in Figure 1A are replaced by a single larger cylinder encompassing the ensemble (light blue cylinder in Figure 1B). In other words, the extracellular current near each neuron can be added to obtain an aggregate current that flows in the extracellular space around the ensemble. Similarly, current flowing along the dendrites of each neuron (in the intracellular space) can be added to obtain an aggregate current that flows within the ensemble: the interface between the intracellular and extracellular domains retains the same cylindrical symmetry and is represented by the grey cylinder in Figure 1B.

In brief, the bidomain model represents the intracellular and extracellular spaces, separated by neuronal membranes, and relates transmembrane potentials and tissue conductivities to the resulting extracellular potentials and electric fields. It hass been previously used to describe the relationship between intracellular and extracellular potentials, neuronal excitability and the generation of extracellular electric fields. Its applications include modelling electrical and magnetic stimulation (Basser and Roth 2000; Meffin et al. 2014; Schwartz et al. 2016), interpreting extracellular potentials in the auditory brainstem (Mc Laughlin et al. 2010; Goldwyn et al. 2017), and investigating ephaptic interactions between neuronal populations (Goldwyn and Rinzel 2016; Chun and Peng 2026). More recently, the bidomain model has been extended to the mesoscale to estimate endogenous electric fields generated by cortical neural ensembles and investigate their roles in working memory, representational stability, trial-to-trial variability in neural activity and depression (Pinotsis and Miller 2022; Pinotsis and Miller 2023; Pinotsis et al. 2026; Pinotsis and Miller 2026). Here, we follow a similar approach and use the model for investigating interactions between endogenous electric fields and neural activity.

In earlier work (Pinotsis and Miller 2023), we showed that Equations (1) when coupled with Equations (4) lead to the following expressions for the coupling between neural activity and extracellular potential or electric fields

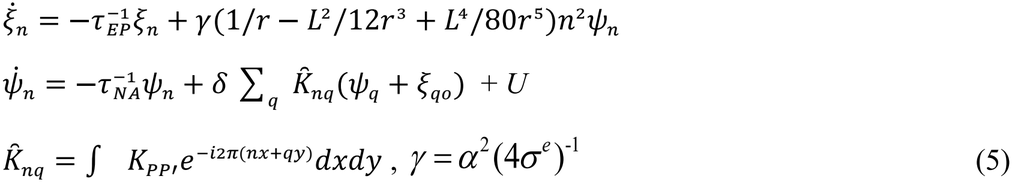

In these equations, *ξ_n_* and *ψ _n_* are called the Fourier coefficients or modes of the extracellular potential *V^e^* and neural activity *X_E_*, defined by 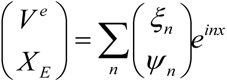 and *U* is input to the cortical patch occupied by the neural population. *ξ_q_*_0_ are the values of the extracellular electric potential (EP) on the exterior of the ensemble membrane (surface of grey cylinder with radius *α* and *σ^e^* extracellular conductivity in Figure 1A). Intuitively, a Fourier expansion implies that *V^e^* and *X_E_* are superpositions of planar waves *e^inx^* with amplitudes given by *ξ_n_* and *ψ _n_*. The rate of change of the neural activity modes, *ψ̇_n_*, depends on the extracellular potential modes, *ξ*_q₀_, at the exterior of the membrane and the exogenous stochastic input, *U*. Invoking the slaving principle of synergetics, we distinguish between slow and fast dynamical modes. This distinction constitutes a modelling hypothesis that requires empirical justification. In Pinotsis and Miller (2022b), we showed that electric fields exhibited greater stability across trials than neural activity, as evidenced by higher correlations between single-trial estimates of electric fields than between corresponding estimates of neural activity. Motivated by these findings, we assume that the extracellular potential modes, *ξ*_q₀_, evolve on slower timescales than the transmembrane potential modes, *ψ_n_*. More details can be found in (Pinotsis and Miller 2023). Note that Equations (5) are not used in *Results.* They are only used to motivate hypotheses. Had we used (5) when testing them in *Results,* this might bias our findings.

The attractor state Φ_0*n*_ (Ξ, *X_E_*) corresponds to LFPs or other population activity observed during fixation or memory delay period (Chumbley et al. 2008; Miller et al. 2018; Pinotsis et al. 2019; Pinotsis and Miller 2023). Following some change in the external input from *U* to *U’*, e.g. a contrast increase to 25% as in our experiment, the attractor Φ_0_*_n_* (Ξ, *X_E_*) will change because the electrical energy Ξ in the patch of the brain occupied by the population changes. Changing the attractor state Φ_0*n*_ (Ξ, *X_E_*) implies that the average population membrane potential *Χ_Ε_* (and spiking) change. Thus, the electric field produced by the neural population changes too—which is circular causality, see (Pinotsis et al. 2026) for a discussion. Below we describe these bilateral electric field and activity changes. We use the membrane modes *ψ_n_* and extracellular potential modes *ξ_n_* appearing in Equation (5). We consider the electrical energy Ξ = Ξ(*E^e^*) associated with the neural population occupying a patch under and LFP electrode from which we record data. Assuming this is generated by an extracellular electrical field *E^e^* (Jackson 1999), the electrical energy Ξ = Ξ(*E^e^*) is given by

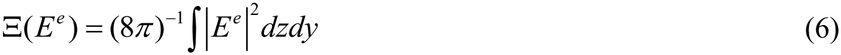

In synergetics, the electrical energy is a control parameter that changes mesoscale electrical patterns and brain waves. The electric field *E^e^* —and the corresponding extracellular potential modes *ξ_n_* —will depend on the electrical energy Ξ: if the energy Ξ changes to a new value Ξ_1_, e.g. as a result of a contrast increase from 12.5% to 25%, the electric field and potential will change too. Because of ephaptic coupling, this will also lead to changes in neural responses and gain. The ensemble will move to a new attractor state. To characterize these attractor shifts mathematically, we consider the eigenvalues of Equations (5) and ask how they change when input changes. Assuming for simplicity, that interactions between first order modes might explain the largest variance, Equations (5) become

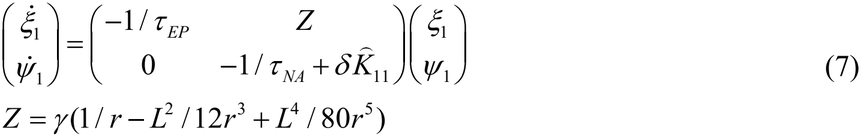

The eigenvalues of the above system are 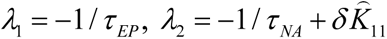. Under the common quasi-static approximation for the electric field, the damping constant for the extracellular potential is much smaller than that for neural activity 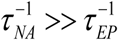 (adiabatic approximation(Haken 1987)). This assumes that the electric field is relaxing very slowly compared with quickly relaxing neural activity. The tissue impedance (or more generally reactance) is assumed to be negligible and electromagnetic propagation effects are negligible (Nunez 1998). In previous work (Pinotsis and Miller 2023), we showed that this suggests that ephaptic coupling is a special case of the slaving principle in synergetics, where the electric fields act as control parameters that constrain neural activity. This confirmed our earlier prediction that fields act as guardrails that funnel neural activity along low dimensional manifolds (Pinotsis and Miller 2022). Thus we can hypothesize that at a timescale of interest the electric field does not change much, that is, *λ*_1_ ≈ 0. At the same time, *λ*_2_ < 0. Also, Equations (7) suggest that the attractor state satisfying the equilibrium condition 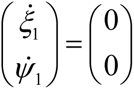 is the solutions of the system

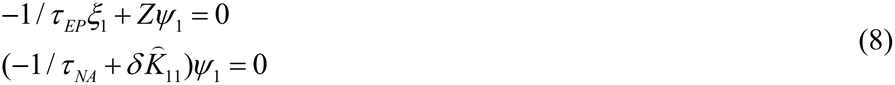

Thus *ψ*_1_ = 0 and a continuum of values of the potential mode *ξ*_1_ = *ξ*_1_(*U*) satisfy the equilibrium condition—forming a line attractor(Seung 1996). This suggests that for some population input *U* (see Equation (5)) with continuous values, the electric potential mode *ξ*_1_ changes gradually and guides fast relaxing neural activity mode *ψ* _1_ back to the equilibrium with timescale given by *λ*_2_, i.e. 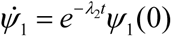, see Figure 1C. This also follows from the separation of timescales implied by the slaving principle(Pinotsis and Miller 2023) that Equations (5) obey, see (Pinotsis and Miller 2023). The slow electric field modes enslave the fast neural activity. This is ephaptic coupling formulated in the language of synergetics, where instantaneous values of neural activity are determined by quasi stable electric fields

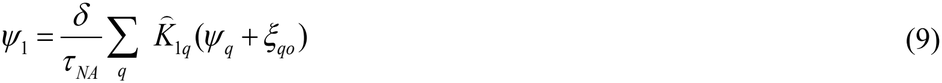

This equation describes how the fast mode of neural activity *ψ* _1_, is enslaved (driven) by the slow, *stable* mode *ξ*_1*o*_ of the electric field (its value on the membrane or cylinder of Figure 1B). This is also related to critical slowing where some modes are strongly correlated over time (Bassett and Bullmore 2009; Chialvo 2010). Crucially, the analysis above suggests that enslavement of neural activity by the electric field could happen in a smooth, graded fashion. We write “could” because this is just a theoretical prediction as the simplified system of Equations (5) neglects nonlinear terms of higher order and is stable for small enough perturbations – “asymptotically stable” in the language of dynamical systems. Equations (5) predict small fluctuations around the attractor state, in the form of Turing patterns that decay back to the equilibrium. Also, for simplicity, when deriving Equations (7) from (5) we have only considered Fourier modes of first order and neglected interactions between higher Fourier modes. This would involve eigenvalues corresponding to the eigenvectors of the connectivity 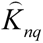. The predicted dynamics do not have to coincide with the LFP activity actually measured in the lab, which might include nonlinear or higher terms and large fluctuations. We had encountered a similar situation in a memory paradigm (Pinotsis and Miller 2023), where only certain remembered angles included ephaptically induced fluctuations that were small enough and could be predicted by Equations (4). Despite these simplifications, the above analyses offer some useful insights. First, note the effect on neural gain: It is known that the damping constant *τ _NA_* changes for different contrast levels (inputs): gamma peaks change in a graded fashion as contrast increases (Ray and Maunsell 2011; Murty et al. 2018). Since 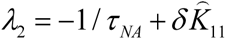, this also implies smooth, gradual changes for the connectivity weight *K*_11_ —a proxy for neural gain. Second, the electric field mode *ξ_1_* can move along a line attractor for different contrast levels *U*, forming a line in the space of the Fourier mode *ξ*_1_ = *ξ*_1_(*U*), see Figure 1C. At the same time, neural activity *ψ* _1_ relaxes on this line regardless from its starting point and *U*. To sum, the above analyses motivate the following hypotheses: 1) changes in input (contrast level) might lead to changes in the energy of the neural population and its electric field, which then might turn around and modulate neural gain; and 2) in the case of small ephaptic fluctuations (asymptotic stability), e.g. for small enough cortical inputs *U*, the electric field forms a line attractor and gradual changes in input can lead to smooth, graded changes in neural gain. We will test these hypotheses in *Results*.

### Correlation Analysis

Statistical significance of linear contrast trends was assessed using 10,000 permutations of whole-trial contrast labels. Regression t-statistics were calculated for each permutation, and family-wise error rate (FWER) correction was applied across the electric field and neural activity regressions. Identical permutations were applied to both datasets, preserving their trial-level dependence. The maximum absolute t-statistic across the two regressions was retained for each permutation to construct a joint null distribution. Corrected two-sided p-values were calculated by comparing the observed absolute t-statistics against this maximum-statistic distribution.

To identify candidate channel clusters and temporal intervals where ephaptic coupling strength (EC) –gain association might be significant across contrasts we performed an exploratory analysis based on Spearman correlations. We also applied family-wise error rate (FWER) correction to account for multiple comparisons. We allowed the direction of the EC–gain relationship to vary across contrast conditions. For each condition and EC sample, Spearman rank correlations were calculated across trials between EC and gain at every available channel. This generated a contrast × EC-sample × channel gain correlation map.

Spatial cluster inference was then performed along the channel gain dimension. At each EC sample and contrast separately, channels with an uncorrected correlation significance level of *p*<.05 were considered eligible for cluster formation. Spatially adjacent channels were grouped only when they showed associations of the same sign; positive and negative correlations therefore formed separate clusters. Cluster mass was defined as the sum of the absolute Spearman correlation coefficients across all channels belonging to the cluster.

Statistical significance of the spatial clusters was assessed using 10,000 permutations. Within each contrast condition, the correspondence between EC and channel gain across trials was broken by randomly permuting the trial order of the channel gain data while retaining the EC data unchanged. The full EC-sample × channel gain correlation map was recalculated for each permutation. For every EC sample, the maximum cluster mass observed across all positive and negative gain clusters was retained. The resulting maximum-cluster distribution therefore provided FWER control over the channel gain search separately for each contrast and EC sample. Observed cluster-level permutation *p*-values were calculated as the proportion of permutation maxima equal to or greater than the observed cluster mass. Clusters with FWER-corrected *p*<.05 were retained.

To identify a broad temporal interval for subsequent analysis, EC time was divided into non-overlapping 100-sample bins. For each bin, the number of first-level FWER-significant spatial clusters and the number of contrast conditions represented by those clusters were calculated, irrespective of association sign. Temporal bins were ranked first by the number of contrasts represented and second by the total number of significant spatial clusters. The highest-ranked bin was designated the temporal seed bin. This procedure prioritised temporal regions in which significant EC–gain associations recurred across multiple contrast levels.

The temporal ROI was then expanded from the seed bin by examining adjacent 100-sample temporal bins for recurrence of the selected spatial channel range. A fixed continuation threshold of four contrast conditions was used: an adjacent bin was included only when the selected spatial ROI was represented in at least four contrast conditions. Temporal expansion proceeded contiguously in both directions from the seed bin and stopped in each direction at the first adjacent bin failing to meet this criterion. This procedure produced a broad, data-driven temporal-spatial ROI for subsequent analysis. Note that the analysis above is an exploratory discovery procedure. Precise temporal inference was implemented below using temporal cluster-based permutation FWER correction.

Using the spatial ROIs and the common temporal ROI obtained above, gain was averaged across channels comprising a cluster, whereas single trial EC estimates were retained. At each EC sample, linear models were fitted across all trials. Gain was standardized before model fitting, and contrast was treated as a categorical factor with nine levels. The reduced model contained the main effects of gain and contrast (EC ∼ Gain + Contrast), whereas the full model additionally contained the Gain × Contrast interaction (EC ∼ Gain + Contrast + Gain × Contrast). The improvement in model fit produced by adding the interaction terms was quantified using an F statistic. This assessed whether the relationship between gain and EC differed across contrast conditions. Temporal multiple-comparison correction was performed using cluster-based permutation inference. EC samples at which the Gain × Contrast interaction exceeded a pointwise cluster-forming threshold of *p*<.05 were grouped into temporal clusters when they were contiguous in the original EC sample sequence. Temporal cluster mass was defined as the sum of the interaction F statistics across all samples belonging to a cluster.

Statistical significance of the temporal clusters was assessed using 10,000 Freedman–Lane-style residual permutations under the reduced model. At each EC sample, fitted values and residuals were obtained from the reduced model. For each permutation, reduced-model residuals were randomly permuted among trials within each contrast condition and added back to the corresponding reduced-model fitted values to generate a permuted EC outcome. The same permutation of trial indices was applied across all EC samples to preserve their temporal dependence. The Gain × Contrast F statistic was then recalculated at every EC sample, supra-threshold temporal clusters were identified using the same cluster-forming criterion, and the largest temporal cluster mass was retained from each permutation. The resulting distribution of maximum temporal cluster masses provided family-wise error rate (FWER) control. Temporal clusters with *p*FWER<.05 were considered significant.

To assess the temporal generalisability of the observed relationships, the above analysis was repeated across the entire EC epoch (999 retained samples), keeping the direction-specific spatial ROIs fixed. Temporal cluster-based FWER correction was performed across the entire epoch. In addition, the mean interaction F statistic was calculated within overlapping 100-sample windows advanced in 20-sample steps to characterise the temporal distribution of the interaction. This sliding-window analysis was descriptive and did not involve additional significance testing.

To assess spatial generalisability, the Gain × Contrast interaction analysis was repeated within the common temporal ROI across multiple gain-channel configurations. These comprised the original spatial ROI, all distinct spatial channel ranges identified as significant in the exploratory analysis within this temporal interval, and systematic non-overlapping channel groups of the same width as the original spatial ROI. Duplicate configurations were removed, yielding 34 candidate spatial configurations in each direction. The same cluster-forming criterion and temporal cluster-mass statistic were applied separately to each spatial configuration. For each permutation, the same trial-index permutation was applied across all EC samples and spatial configurations, and the maximum temporal cluster mass across all configurations was retained. The resulting null distribution provided joint FWER correction across temporal clusters and spatial configurations. Note that analyses were exploratory and conditional on the initial ROI selection.

To characterise differences in the EC –channel gain relationship underlying the Gain × Contrast interaction, pairwise comparisons of contrast-specific regression slopes were then performed within each significant temporal cluster. EC was first averaged across all samples belonging to the cluster separately for each trial, producing a single cluster-averaged EC value per trial. All possible pairs of the nine contrast conditions were then compared, resulting in 36 pairwise comparisons. For each pair, trials from the two relevant contrast conditions were combined and gain was standardised across those trials. A linear model was fitted containing the main effects of gain and contrast and their interaction (EC_cluster ∼ Gain + Contrast + Gain × Contrast). Contrast was represented as a binary factor identifying the two conditions. The Gain × Contrast coefficient therefore quantified the difference in the EC–to–gain regression slope.

Statistical significance of each pairwise slope difference was assessed using a two-sided permutation test with 10,000 Freedman–Lane residual permutations. For each contrast pair, the reduced model contained the main effects of gain and contrast but omitted the Gain × Contrast interaction. Residuals from this reduced model were randomly permuted among trials separately within each contrast condition and added back to the reduced-model fitted values. The full model, including the Gain × Contrast interaction, was then refitted to the permuted outcome, and the *t* statistic associated with the interaction coefficient was retained. Two-sided permutation probabilities were calculated by comparing the absolute observed interaction *t* statistic with the distribution of absolute permuted *t* statistics, using the Monte Carlo correction.

Because nine contrast conditions produced 36 pairwise slope comparisons, permutation probabilities were corrected for multiple comparisons using the Benjamini–Hochberg false discovery rate (BH-FDR) procedure at *q=*.05. FDR correction was applied across the complete family of 36 pairwise comparisons separately within each eligible temporal cluster. Pairwise differences with BH-FDR-adjusted probabilities below .05 were considered significant.

To assess the out-of-sample generalisability of the gain × contrast interaction, the reduced and full models described in Step 2 were compared using five-fold, contrast-stratified cross-validation. Spatial and temporal ROIs were independently identified within each training fold, and prediction performance was evaluated on held-out trials. The predictive contribution of the interaction was quantified as the difference in mean squared error between the reduced and full models, both across the full epoch and within the training-selected temporal ROI.

## Results

### Mid-range sensory drive destabilizes brain dynamics

To examine how different contrast levels changed neural dynamics and the electric field produced by them, we analysed Local Field Potential (LFP) data from a visual fixation task (*Methods*). Spontaneous activity was recorded across different contrast conditions. Monkeys were viewing sinusoidal gratings presented at different contrast levels (0–100%) while maintaining fixation. We analysed epochs of 500ms duration for each contrast level.

First, we computed the largest Lyapunov exponent using the approach summarized in *Methods*. This was done after reconstructing an attractor in phase space using Takens theorem and considering deviations from it (Rosenstein et al. 1993; Pinotsis et al. 2026). Lyapunov exponents characterize the sensitivity of a system to small perturbations by measuring the average exponential rate at which nearby trajectories in phase space diverge or converge from an attractor state. Attractors have been extensively used to explain a wide range of brain functions (Deco and Jirsa 2012; Breakspear 2017). They describe how neural populations can maintain, transition between, and flexibly organize cognitive processes (Chumbley et al. 2008; Burak and Fiete 2009). Attractor dynamics are also thought to underlie oscillatory brain activity and the emergence of coordinated large-scale neural rhythms (Miller et al. 2018; Pinotsis et al. 2019). Similarly, we assumed attractor dynamics in our steady state LFP data.

LFPs are thought to originate predominantly from the spatiotemporal summation of transmembrane currents associated with excitatory and inhibitory synaptic activity (Buzsáki et al. 2012; Einevoll et al. 2013; Haider et al. 2016). In other words, they are generated from inter-neuronal signalling. Within the framework of synergetics, they describe local cooperative and competitive interactions between individual elements, that is, neurons and their dynamics. Synergetics suggests that besides individual elements there is another set of parameters. These are called order parameters and describe emergent properties like oscillatory electric fields. These emerge from the collective dynamics of individual elements; here the electric fields generated by neural populations. These constrain the dynamics of individual neurons via ephaptic effects. We first looked at the stability of individual elements, that is neuronal dynamics (using LFPs as their proxy) and also the stability of electric fields. We thus computed two sets of Lyapunov exponents based on two different time series. The first time series used direct recordings of neural activity obtained with LFP; the second used predictions from the electric field that emerged from this neural activity based on the bidomain model described in *Methods*. The model takes LFP data as input and outputs the electric fields that emerge from them. We thus obtained two sets of Lyapunov exponents: one corresponding to neural activity and another corresponding to electric fields. Each of the LFP electrodes thus provided two exponents for each contrast level. The results of our analyses are shown in Figure 2 below.

**Figure 2.**
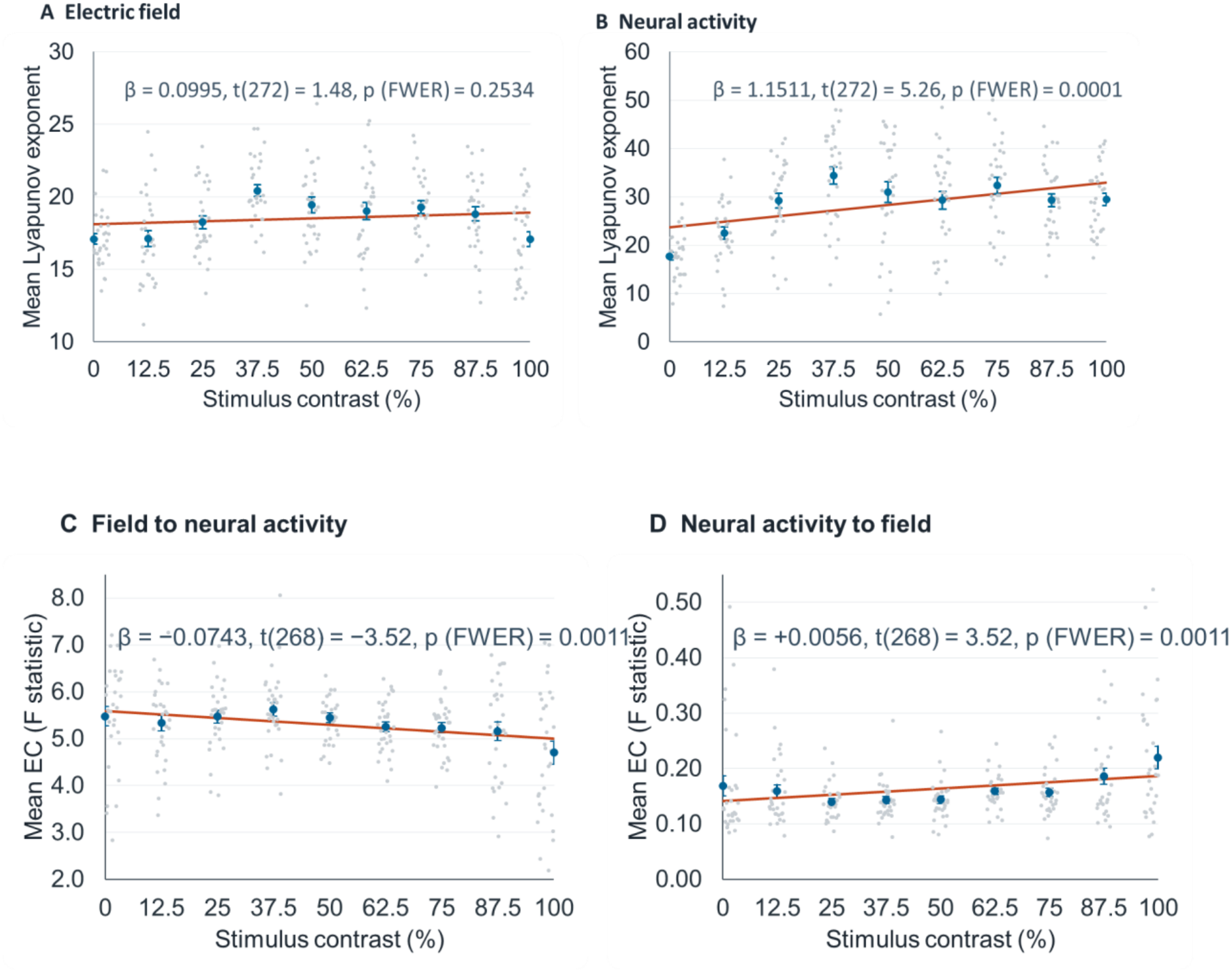
**A)-B)** Lyapunov exponents based on attractor reconstruction using Takens theorem for different contrast levels alongside means and standard deviation over channels. A) Electric field and (B) neural activity. Grey dots represent individual trial values, blue circles and error bars indicate condition means ± SEM, and red lines represent linear regression fits. Regression coefficients (β) quantify the estimated change in Lyapunov exponent per 12.5-percentage-point increase in stimulus contrast. Statistical significance was assessed using 10,000 trial-label permutations, with family-wise error rate (FWER) correction across the two measures. Neural activity exhibited a significant positive linear trend with contrast (β = 1.1511, *p* = 0.0001), whereas the electric field did not (β = 0.0995, *p* = 0.2534). Each analysis included 274 trials across nine contrast conditions. **C)** Ephaptic coupling strength (EC) from the electric field to neural activity and **(D)** EC from neural activity to the electric field as a function of stimulus contrast. Grey dots represent individual trial-level EC values averaged across the full recording epoch (999 valid temporal samples). Blue circles and error bars indicate mean ± SEM across 30 trials per contrast condition. Orange lines represent the fitted linear regression models. Regression coefficients (β) indicate the estimated change in EC per 12.5-percentage-point increase in contrast. Statistical significance was assessed using 10,000 trial-level permutations with maximum-statistic family-wise error rate (FWER) correction across both EC directions. Significant opposing linear trends were observed in the two directions (both *p*= 0.0011).

Figure 2A shows the largest Lyapunov exponents based on electric fields. Different contrast levels are shown on the vertical axis with contrast increasing from left to right. Lyapunov exponent values are shown on the vertical axis. These plots summarize exponents over electrodes alongside their mean and standard deviation. The corresponding results for neural activity are shown in Figure 2B. Note that in accord with cytoelectric coupling (Pinotsis et al. 2023) and results in other datasets (Pinotsis and Miller 2023; Pinotsis et al. 2026), Lyapunov exponents for electric fields (Figure 2B) are smaller than the corresponding exponents for neural activity (Figure 2A) – because fields evolve slowly in comparison to fast relaxing neural activity and guide neurons along low dimensional manifolds to perform information processing (see *Methods* for details).

Lyapunov exponents for neural activity have values around 35s^-1^ which corresponds to a divergence time of 28ms, and are 100% faster than Lyapunov exponents of around 17 s^-1^ for the electric field (divergence time of 60ms). Both seem to increase from low (0% contrast) to intermediate (37.5% contrast) levels and the decrease toward high contrast. Overall, it seems that increasing sensory drive had a U-shaped effect, first destabilizing and then stabilizing brain dynamics. To quantitatively assess the dependence of dynamical instability on contrast, Lyapunov exponents were averaged across all 39 available channels separately for each trial and regressed against stimulus contrast (Figures 2A,2B). The analysis included 274 trials across the nine contrast conditions. Neural activity exhibited a significant positive linear trend (β = 1.1511 per 12.5-percentage increase in contrast, *t*(272) = 5.26, R² = 0.0922, *p*= 0.0001, FWER-corrected), whereas no significant linear trend was observed for the electric field (β = 0.0995, *t*(272) = 1.48, R² = 0.0080, *p* = 0.2534, FWER-corrected). Overall, increasing sensory drive from low to moderate levels had a destabilizing effect on neural activity.

### Neural activity to field coupling increases as sensory drive increases

Above we found that increasing sensory drive to mid-range values (37.5% contrast) seemed to have destabilizing effects on brain dynamics. This suggests that the interactions between neural activity and electric fields generated by neurons change as drive increases. Such interactions can be described by ephaptic coupling (EC) strength. To estimate this we use an approach based on Granger causality detailed in (Pinotsis and Miller 2023), see also *Methods*. Ephaptic coupling refers to the influence that endogenous electric fields generated by neural activity exert back on nearby neurons, thereby forming a feedback loop between neural activity and the surrounding electric field. As neurons become active, transmembrane currents generate extracellular electric fields. These fields can, in turn, alter the membrane potentials and excitability of nearby neurons, potentially modifying their subsequent activity. Thus, neural activity generates electric fields, while those same fields can feed back onto the neural populations that produced them or onto neighbouring populations, creating a bidirectional interaction between neural activity and its extracellular electrical environment. In brief, when electric fields change, their dependence and effect on neural activity would change. To test this, we computed the ephaptic coupling strength as sensory drive increased and asked if depends on contrast levels.

Following (Pinotsis and Miller 2023), EC strength was calculated for all trials and contrast conditions for electric field to neural activity (top down) and the reverse direction (bottom up). The vertical axis in Figure 2C shows the EC strength in the field to neuron direction across different contrast levels. Estimates from different electrodes also show the mean and standard deviation. The corresponding strengths in the bottom up direction are shown in Figure 2D. We observe that field to neuron are larger than bottom up strengths, similarly to earlier results using different datasets (Pinotsis and Miller 2023; Pinotsis et al. 2026). Note that the Granger causality magnitude F in Figure 2C quantifies the logarithmic reduction in residual prediction error variance upon inclusion of extracellular field information, rather than the proportion of total neural activity variance explained (Barnett and Seth 2014).

Consequently, large F values indicate substantial additional predictive information provided by extracellular fields, conditional on the other predictors, but do not imply that ephaptic coupling accounts for most of the neural activity variance or that contributions from other physiological mechanisms are negligible. EC was averaged across the full recording epoch (999 valid temporal samples) independently for each trial and regressed against stimulus contrast, separately for the two EC directions. Statistical significance was assessed using 10,000 trial-level permutations, with maximum-statistic FWER correction across both directions. The analysis revealed significant but opposing linear trends (Figures 2D,E). For each contrast increment of 12.5 percentage points, EC from the electric field to neural activity decreased (β = −0.0743, *t*(268) = −3.52, *p*= 0.0011, R² = 0.044), whereas EC from neural activity to the electric field increased (β = 0.0056, *t*(268) = 3.52, *p*= 0.0011, R² = 0.044).

Although both linear trends were statistically significant, the proportion of trial-to-trial variability in mean EC explained by contrast was small (approximately 4.4% in each direction). Overall, as contrast increased the coupling from neural activity to electric fields increased and from fields to neural activity decreased.

### Correlations between neural gain and EC strength change when sensory drive changes

Earlier we found that as contrast, or sensory drive, increased the neural ensemble from which we recorded LFP data seems to be getting more strongly coupled to the emergent electric fields, while they decrease their effect on neural activity. When combined with the cytoelectric coupling hypothesis, these results suggest a reciprocal relationship between EC strength and neural gain: The cytoelectric coupling hypothesis proposes that endogenous electric fields actively guide brain activity along low dimensional stable routes (attractors) toward homeostasis and efficient information processing. At the same time, neural gain characterizes attractors, i.e. homeostatic operating points, and input-output relations in neural populations. Thus, electric field influences and neural gain might be related. Besides this argument, the link between ephaptic coupling and neural gain also follows from a formal analysis of a dynamical system describing ephaptic effects included in *Methods*. To test this link, we performed an exploratory analysis. We first asked if there might be spatial clusters where EC strength and gain might be related. We thus identified candidate channels groups across contrast conditions. For each condition and EC sample, Spearman rank correlations were calculated across trials between EC and gain at every available channel (*Methods*). To identify a broad temporal interval for subsequent analysis, EC time was divided into non-overlapping 100-sample bins. For each bin, the number of first-level FWER-significant spatial clusters and the number of contrast conditions represented by those clusters were calculated. Temporal bins were ranked first by the number of contrasts represented and second by the total number of significant spatial clusters. The neural activity was sampled at 2 kHz (sampling interval of 0.5 ms), yielding 1,000 temporal samples per 500-ms trial epoch.

For the field-to-neural activity direction, the 701–800 temporal bin was selected as the temporal seed, containing 108 significant spatial clusters across all nine contrast conditions (Figure 3A). Gain channels 2–4 constituted the highest-ranked recurring spatial configuration, represented across five contrast conditions (Figure 3C) and exhibiting 16 significant cluster occurrences (Figure 3E). The four-contrast continuation criterion was satisfied in the adjacent 801–900 interval, but not in the preceding 601–700 or subsequent 901–1000 intervals, yielding a contiguous temporal ROI spanning samples 701–900.

**Figure 3.**
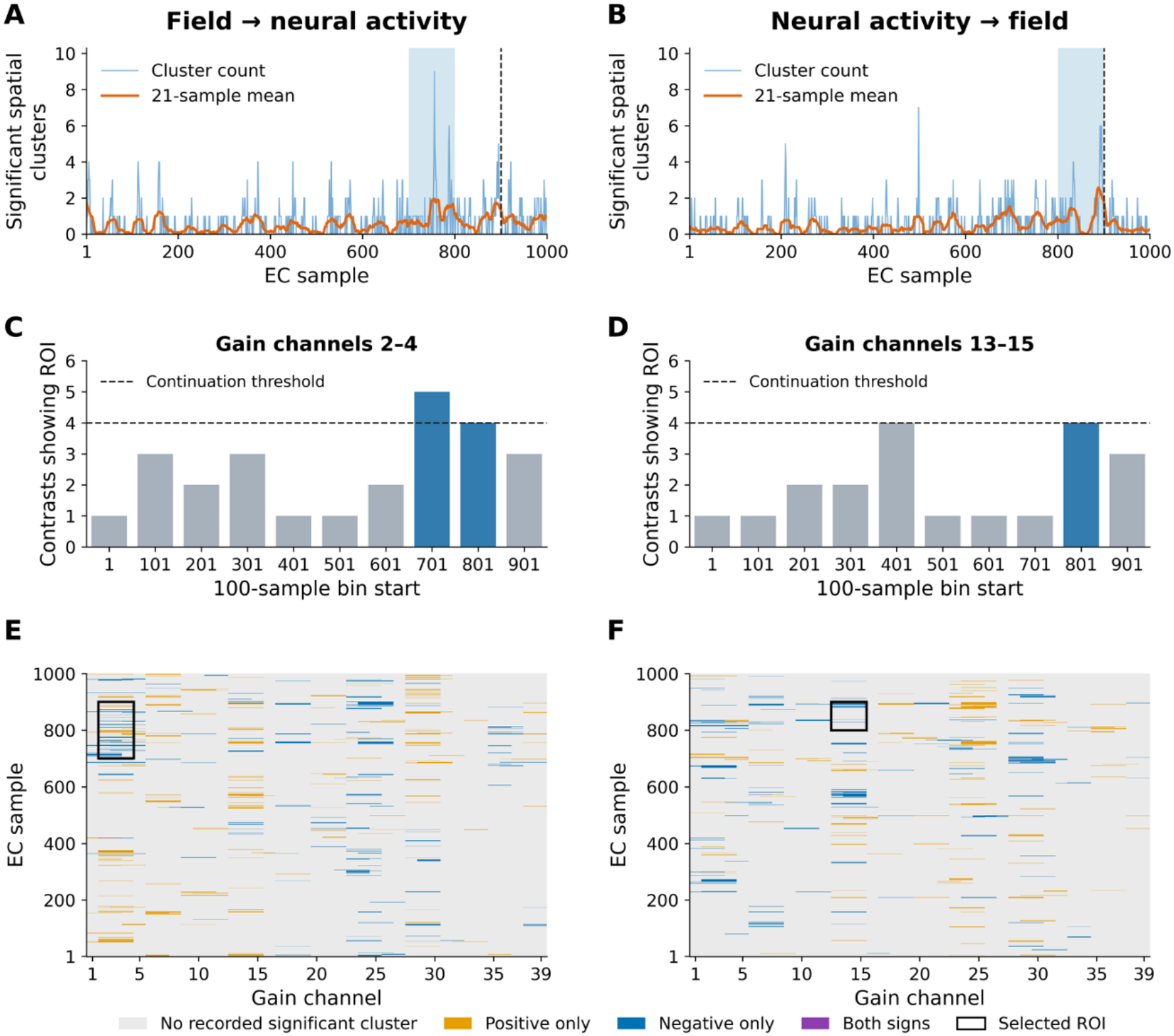
Spatiotemporal identification of candidate gain–EC correlations. **A–B.** Number of significant spatial clusters at each EC sample across nine contrast conditions for the field-to-neural activity and neural activity-to-field directions, respectively. Blue traces show raw counts and orange traces show 21-sample moving averages. Shading indicates the direction-specific temporal seeds (701–800 and 801–900, respectively); dashed lines mark the direction-specific temporal ROI ends. **C–D.** Number of distinct contrast conditions exhibiting the exact selected spatial pattern (channels 2–4 and 13–15, respectively) within successive non-overlapping 100-sample bins. Blue bars indicate bins included in the selected temporal ROI; grey bars indicate other bins. The horizontal dashed line denotes the four-contrast continuation criterion. The selected temporal ROIs were 701–900 and 801–900, respectively. **E–F.** Spatiotemporal distribution of significant spatial clusters across contrast conditions. Colours distinguish positive-only, negative-only, both-sign and no recorded significant cluster locations. Black rectangles delineate the direction-specific ROIs. The common exploratory temporal ROI spans samples 801–900, with direction-specific spatial ROIs comprising channels 2–4 and 13–15, respectively. Spatial clusters were identified using trial-wise Spearman correlations and 10,000 permutations, with spatial cluster-level FWER correction within each contrast and EC sample (p<0.05). The maps show cluster membership, not correlation magnitude. Note that these are exploratory results.

For the reverse neural activity-to-field direction, the 801–900 temporal bin was selected as the temporal seed, containing 103 significant spatial clusters across seven contrast conditions (Figure 3B). Gain channels 13–15 constituted the highest-ranked recurring spatial configurations, represented across four contrast conditions (Figure 3D) and exhibiting 14 significant cluster occurrences (Figure 3F). Temporal continuation required the selected spatial pattern to recur in at least four contrast conditions in an adjacent 100-sample bin.

Neither the preceding 701–800 interval nor the subsequent 901–1000 interval satisfied this criterion, with the selected spatial pattern occurring across one and three contrast conditions, respectively. The resulting temporal ROI was therefore restricted to samples 801–900.

Notably, although the direction-specific analyses identified distinct spatial configurations, their temporal ROIs overlapped (801–900). Given the hypothesised reciprocal nature of ephaptic interactions between neural activity and the electric field, we identified a common exploratory temporal ROI by considering the overlap between the direction-specific temporal ROIs. This yielded a common temporal ROI comprising gain channels 2–4 and 13–15, respectively. An additional period of recurrence was observed in the neural activity-to-field direction during samples 401–500, where the selected spatial configuration satisfied the four-contrast recurrence criterion. However, this earlier interval was not incorporated into the final ROI because it was temporally discontinuous with the selected seed interval. These findings indicate that gain–EC associations were not exclusive to the selected spatiotemporal ROIs and motivate subsequent assessment of their temporal and spatial generalisability.

Then, we considered temporal inference over time. We used temporal cluster-based FWER correction (*Methods*). Gain was averaged across the three selected channels, and the Gain × Contrast interaction was evaluated separately at each of the 100 EC samples (801-900). In the field to neural activity direction, nine temporal clusters exceeded the pointwise cluster-forming threshold (*p*<.05), and cluster extended from samples 806–813 approached the corrected significance threshold (*p*FWER=.0504; Figure 4A). This suggests that the relationship between gain and bottom up EC strength can differ across contrast conditions. No cluster survived the FWER correction in the field to activity direction (Figure 4B).

**Figure 4.**
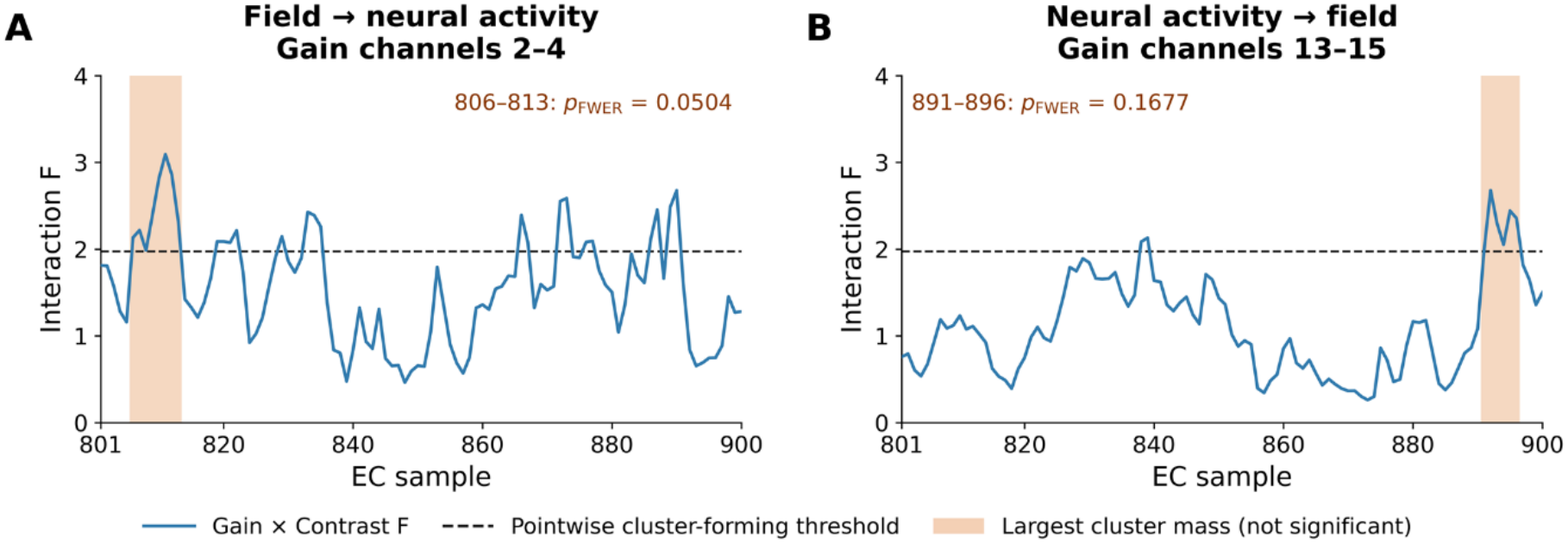
Contrast-dependent modulation of gain–EC relationships within the selected temporal ROI. **A–B.** Pointwise F-statistics for the Gain × Contrast interaction over EC samples 801–900, using mean gain across channels 2–4 (field to neural activity) and 13–15 (neural activity to field), respectively. Blue traces show the observed interaction F-statistic (df = 8, 252); the horizontal dashed line indicates the pointwise cluster-forming threshold (F = 1.9753, p = .05). Orange shading denotes the temporal cluster with the largest cluster mass in each direction, with the corresponding cluster-level FWER-corrected p-values indicated. Temporal FWER correction was based on 10,000 residual permutations within contrast conditions, separately for each direction.

To assess whether contrast-dependent modulation of the gain–EC relationship extended beyond the selected temporal ROI, we repeated the Gain × Contrast interaction analysis across the entire EC epoch, retaining the direction-specific spatial ROIs *(Methods)*. In the field-to-neural activity direction, 45 temporal clusters exceeded the pointwise cluster-forming threshold, with the strongest cluster extending from samples 364–376 (*p*FWER =.0757).

When correction was extended across the entire epoch, the cluster spanning samples 806–813 was no longer close to the significance threshold (*p*FWER =.4162). In the neural activity-to-field direction, eight temporal clusters were identified, with the strongest extending from samples 561–570 (*p*FWER =.4322). No temporal cluster survived FWER correction in either direction (Supplementary Figure S1A–B).

To further characterise the temporal distribution of the interaction, we calculated the mean interaction F-statistic within sliding 100-sample windows advanced in 20-sample steps. The largest mean F-statistics occurred during samples 321–420 in the field-to-neural activity direction and samples 481–580 in the reverse direction (Supplementary Figure S1C–D). These descriptive analyses indicate that the interaction was not uniquely concentrated within the selected temporal ROI.

We next assessed the spatial specificity of the observed interactions by repeating the analysis across 34 candidate gain-channel configurations in each EC direction, retaining the common temporal ROI spanning samples 801–900 *(Methods)*. FWER correction was performed jointly across temporal clusters and candidate spatial configurations. In the field to neural activity direction, the strongest temporal cluster was identified for gain channels 31–33 during samples 888–900 (*p*FWER =.1035). In the neural activity to field direction, the strongest cluster was identified for channels 28–30 during samples 826–852 (*p*FWER =.0872). Neither cluster survived joint FWER correction. Furthermore, the clusters within the original direction-specific spatial ROIs did not survive joint correction (*p*FWER ==.5759 and .9379, respectively; Supplementary Figure S2).

Because the Gain × Contrast interaction within EC samples 806–813 approached the temporal cluster-level significance threshold (*p*FWER=.0504), exploratory pairwise comparisons were performed to determine whether contrast conditions differed in their gain–EC regression slopes. All 36 pairwise comparisons among the nine contrast conditions were assessed using permutation tests, with BH-FDR correction applied across the complete set of comparisons. 12 comparisons yielded uncorrected permutation p-values below .05, and two pairwise slope differences survived correction. The gain–EC slope differed significantly between the 0% and 12.5% contrast conditions, changing from a positive slope at 0% (*β*=0.00206) to a negative slope at 12.5% (*β*=−0.00218; slope difference=−0.00425, *t*=−3.337, permutation *p*=.00160, BH-FDR *q*=.0324; Figure 5A). A significant difference was also observed between the 12.5% and 75% conditions, with the negative slope at 12.5% differing from the positive slope at 75% (*β*=0.00145; slope difference=0.00364, *t*=3.298, permutation *p*=.00180, BH-FDR *q*=.0324). No other pairwise slope comparison survived BH-FDR correction. These exploratory findings indicate that the trend Gain × Contrast interaction was primarily characterised by a reversal in the direction of the gain–EC relationship at 12.5% contrast relative to the 0% and 75% conditions. Given the non-significant preceding omnibus interaction and the exploratory selection of the spatiotemporal ROI, these findings should be interpreted cautiously.

**Figure 5.**
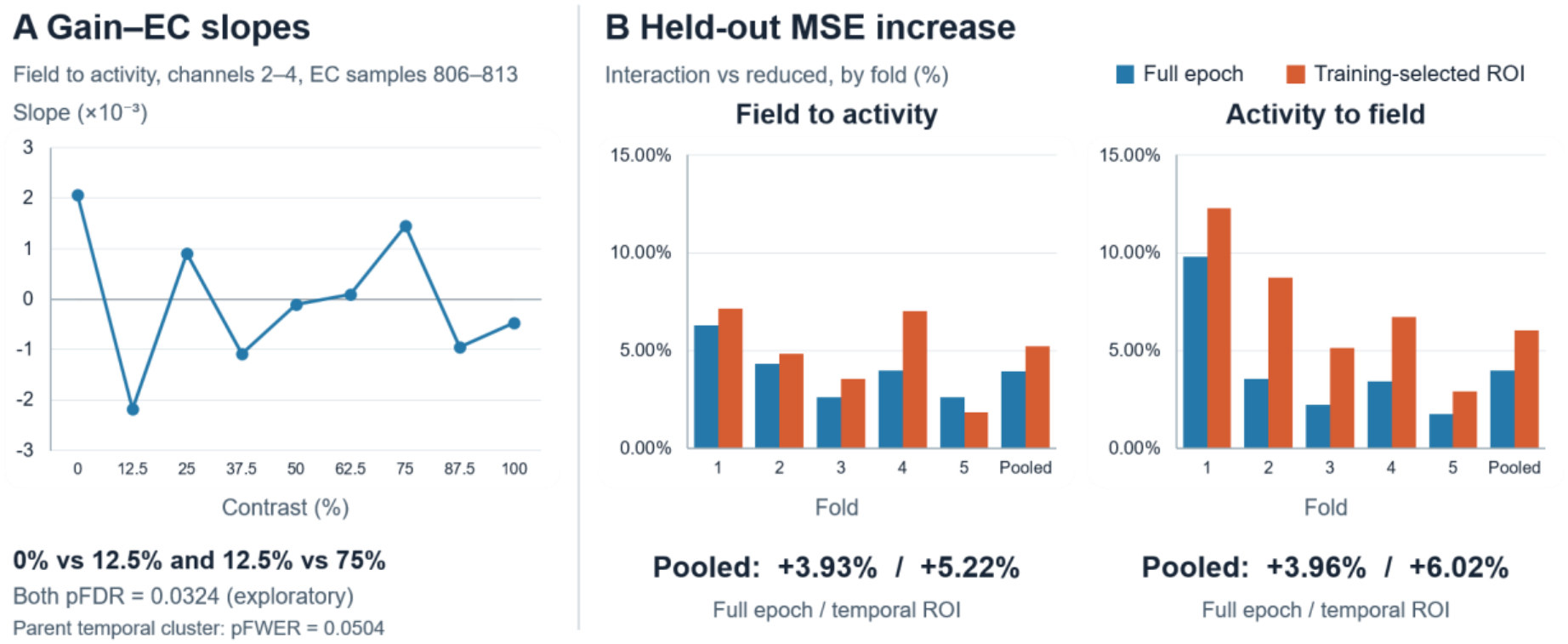
Contrast-specific gain–EC relationships and their out-of-sample predictive validity. (A) Contrast-specific regression slopes between gain and EC in the field-to-activity direction, using gain channels 2–4 and EC samples 806–813. Pairwise slope differences between 0% and 12.5% contrast and between 12.5% and 75% contrast survived FDR correction (both pFDR = 0.0324). These comparisons were exploratory. (B) Percentage increase in held-out mean squared error (MSE) for the full interaction model relative to the reduced model across five cross-validation folds and pooled observations, separately for both EC directions. Blue and orange bars represent the full epoch and training-selected temporal ROI, respectively.

To evaluate whether the observed gain–EC relationship generalised to independent trials, we performed a stratified five-fold cross-validation analysis. Spatial and temporal ROI identification, gain z-scoring and model fitting were performed exclusively using the training trials, with model performance assessed using the held-out testing trials. For the field-to-neural activity direction, a five-fold cross-validation revealed no predictive advantage of the full model over the reduced model in either EC direction. As shown in Figure 5B (left panel), the relative MSE change was positive across all five folds, both over the full epoch and within the training-selected temporal ROIs. In the field to neural activity direction, pooled relative MSE increases were 3.93% and 5.22%, respectively, compared with 3.96% and 6.02% in the reverse direction (right panel). These findings indicate that incorporating contrast-specific gain slopes did not improve out-of-sample EC prediction in either direction.

Taken together, these results indicate that the exploratory contrast-dependent gain–EC associations did not generalise reliably to held-out trials. Consequently, the cross-validation analysis did not provide independent support for the proposed contrast-dependent modulation of the gain–EC relationship. Nevertheless, the relationship between neural gain and the strength of neural activity-to-field EC may vary across stimulus contrast conditions within samples 801–900 (400–450 ms) for channels 2–4.

## Discussion

We studied interactions between mesoscale electric fields and neural activity during a visual perception paradigm. We asked if ephaptic effects might affect neural gain as stimulus contrast increases. To answer this, we considered data from a monkey passive fixation task while a monkey was looking at a grating stimulus pattern with varying contrast. We first considered the stability of neural activity and electric fields and used Lyapunov exponents to characterize how stability changed as contrast increased. We found that increasing sensory drive from low to moderate levels had a destabilizing effect on neural activity. Our findings also suggested that the electric field was more stable relative to neural activity, similarly to earlier results (Pinotsis and Miller 2023; Pinotsis et al. 2026). The magnitude of the estimated Lyapunov exponents was comparable to that reported previously. Specifically, (Kanders et al. 2017) reported largest Lyapunov exponents of 17.8 s⁻¹ for both subcritical and critical recurrent spiking neuronal networks and 16.4 s⁻¹ for supercritical networks. These values are remarkably close to those estimated here for the electric field (17 s⁻¹) and are of the same order of magnitude as those estimated for neural activity (35 s⁻¹). Furthermore, the persistence of positive Lyapunov exponents at avalanche criticality demonstrates that avalanche criticality and edge-of-chaos criticality need not coincide and that our findings are consistent with critical dynamics. Positive Lyapunov exponents also do not necessarily preclude functional responsiveness, as external stimulation can suppress intrinsically chaotic neuronal dynamics and induce stable stimulus-entrained responses (Rajan et al. 2010).

We then asked how ephaptic effects might change as contrast increased. We combined biophysical modelling with Granger causality (GC; Pinotsis and Miller 2023) and employed a biophysical model that captures neural ensemble connectivity, synaptic filtering, and electric field dynamics. We found that ephaptic coupling and neural gain correlations may differ for different contrast levels during specific time windows and for certain channel configurations. Our results also suggested a monotonic increase in the coupling between neural activity and electric field and a decrease in the reverse direction. These results provide evidence that endogenous electric fields might modulate neural activity in a quantifiable manner, rather than simply producing nonspecific changes in neural excitability. Furthermore, they suggest a potential homeostatic mechanism whereby weaker coupling from neural activity to electric fields is associated with stronger ephaptic influences of electric fields on neurons. This is consistent with the findings of (Pinotsis and Miller 2026), suggesting that greater variability in neural activity is accompanied by stronger top-down organizing influences of endogenous electric fields. A potential mechanistic explanation for these observations is provided by the cytoelectric coupling hypothesis (Pinotsis et al. 2023), which proposes that endogenous electric field oscillations may tune the neuronal cytoskeleton to support efficient information processing. Within this framework, electric fields may exert adaptive regulatory influences on their underlying neuronal sources, contributing to the maintenance of functional organization and modulating behavioral performance. The greater the need for such organization, the stronger the regulatory influence of electric fields may become, and vice versa. Such a mechanism could contribute to homeostatic regulation while supporting efficient neural information processing.

This is also in accord with the communication-through-coherence (CTC) framework. While CTC describes when effective communication occurs, emerging electric fields may be the underlying mechanism guiding interareal communication. Experimental evidence suggests that physiologically weak electric fields can entrain neocortical network activity, regulate spike timing and promote neuronal synchronization (Fröhlich and McCormick 2010; Anastassiou and Koch 2015). Furthermore, (Pinotsis and Miller 2023) found that interareal GC strengths in the FEF—SEF network were greater for electric fields than for neural activity, within-area GC strengths were greater in the field-to-activity direction than in the reverse direction, and temporal windows of significant FEF–SEF field interactions followed local ensemble dynamics as suggested by CTC. In other words, neural gain modulation via ephaptic effects may regulate neuronal responsiveness during temporal windows of effective communication. Previous studies have demonstrated that favorable interareal phase relationships are associated with enhanced behavioral performance (Rohenkohl et al. 2018; Parto-Dezfouli et al. 2023). Thus, emerging electric fields may act as collective regulatory signals, coordinating neuronal excitability and gain with interareal synchronization, thereby facilitating information transfer and potentially enhancing behavioral performance. The strength and timing of ephaptic gain modulation could then predict trial-by-trial variations in behavioral performance, including reaction times and perceptual accuracy. This will be tested elsewhere.

The link between electric fields and neural gain is also motivated by the cytoelectric coupling hypothesis. Although spikes remain essential for processing and transmitting information, cytoelectric coupling extends the classical neural coding framework (Borst and Theunissen 1999) by proposing that higher-level cognition also depends on the collective influence of the brain’s electric fields on neural activity. In this view, electric fields do not merely reflect aggregate neural activity; they emerge from all cytoskeletal structures including filaments, microtubules, neurotransmitters and guide neural activity altering spike timing and amplitude. Crucially these fields are not mere epiphenomena but affect neural activity helping recruit neurons and forming ensembles that maintain and process information (Pinotsis and Miller 2023; Miller et al. 2026).

Field effects on neurons (ephaptic coupling) cannot be easily isolated from synaptic effects, recurrent dynamics and low dimensional neural population trajectories (Churchland et al. 2012) and ephaptic effects are often considered to be weak (Anastassiou and Koch 2015). At the same time, there is a long tradition of causal influences of electric field oscillations on neural binding and synchrony (Singer 1999) that has also been proposed as an efficient way to perform computations (Miller et al. 2026). There is also direct evidence of ephaptic coupling even when chemical synapses and gap junctions are blocked (Han et al. 2018).

Ephaptic effects have been shown to play a role in slices (Jefferys et al. 2012; Anastassiou and Koch 2015; Chiang et al. 2019), spike response latencies (Schmidt et al. 2021), spike synchronization, and synaptic interactions (Anastassiou and Koch 2015). Externally applied fields were found to regulate network dynamics (Deans et al. 2007). Changes in the average membrane potential of the population influenced synaptic currents and the ionic flux in the synapse, along with its plasticity and conductance (Ye and Steiger 2015; Kronberg et al. 2017; Vöröslakos et al. 2018). All in all, these experimental results suggest that electric field interactions with neural activity might change neural processing and how strongly a neuronal population responds to an incoming stimulus, that is, neural gain.

In previous work, we showed that cytoelectric coupling is an application of a general mathematical principle from synergetics, a theory of complex systems (Haken 1987) known as the “slaving principle”. A mathematical explanation based on center manifold theory can be found in Methods. According to this principle the electric field is a slowly evolving (control) parameter that constrain order parameters (effective connectivity or brain waves, Pinotsis et al. 2026; Pinotsis and Miller 2026) and faster, enslaved components (neural activity; Pinotsis and Miller 2023). The slow evolution of electric fields is consistent with the quasi-static approximation commonly adopted in bioelectromagnetism (Nunez 1998) and our results that confirmed fast relaxing neural activity (subthreshold or spiking), slower functional or effective connectivity components (Pinotsis et al. 2019) and quasi-static electric field. This is also described by center manifold theory: although the neural system might have a large number of degrees of freedom, its dynamics converge toward a low-dimensional manifold. In this paper, the center manifold has the form of a line attractor (Seung 1996). We showed in Methods that using a line attractor formalism is mathematically equivalent to assuming a link between ephaptic coupling strength and neural gain.

Our work is a first step toward establishing a systematic relationship between neural gain and ephaptic coupling. Although we confirmed our mathematical prediction that ephaptic coupling correlations with neural gain may differ across contrast levels, we did not confirm a second prediction that gradual changes in cortical input could lead to gradual changes in neural gain. This could be due to the nature of the paradigm that included passive fixation or the presence of nonlinear dynamics in the cortical responses. This hypothesis will be revisited elsewhere.

Our findings are in accord with resonant hierarchies proposed by (Snyder 2026). Within this framework, macroscopic oscillatory activity emerges from local neuronal interactions while, in turn, modulating the dynamics of its underlying cellular substrates. Ephaptic coupling represents a potential biophysical mechanism mediating such reciprocal interactions across scales. Our modelling approach provides a mathematical framework for investigating this mechanism by describing and quantifying the bidirectional relationship between population-level neural activity and endogenous extracellular electric fields. Also, cytoelectric coupling, an extension of ephaptic coupling that includes the cytoskeleton, points to an additional channel of information flow across spatial and temporal scales, complementing synaptic transmission (Pinotsis et al. 2023). Circular causality between endogenous electric fields and neuronal responses mediated by cytoelectric coupling may thus provide a mechanism for simultaneously regulating vast numbers of synaptic connections, proteins, filaments and cytoskeleton structures.

Overall, our work could help explain how externally applied brain stimulation like (Wang and Fridman 2025) interacts with endogenous network dynamics. Rather than viewing stimulation effects as unstructured increases or decreases in neural excitability, a systematic relation between ephaptic effects and neural gain could provide a quantitative assay of how effectively brain stimulation engages the endogenous electric field and the targeted neural population. This could provide a principled way to compare stimulation parameters, identify regimes that most effectively alter circuit dynamics, and potentially account for differences in brain stimulation efficacy across individuals, brain regions, or network states. In other words, a quantitative relationship between aggregate electric fields and neural gain could provide a framework for designing stimulation protocols that reshape dysfunctional circuit dynamics rather than simply altering overall levels of neural activity. This could open new avenues for targeted neuromodulation aimed at reshaping dysfunctional neural circuits, particularly in conditions where precise regulation of neural gain and E/I balance is critical, such as depression, autism, and schizophrenia (Rosenberg et al. 2015; Adams et al. 2016; Díez et al. 2017; Kinjo et al. 2021; Reneaux et al. 2025). It speaks to the role of altered electric fields in the recurrence of depressive symptoms and disease state (Pinotsis et al. 2026). Disruptions of E/I balance may contribute to associated behavioral abnormalities and cognitive deficits (Haider et al. 2006; Rodriguez-Sanchez et al. 2025; Hauke et al. 2026). Our work is relevant to E/I characterization and potentially control, because E/I balance is closely related to neural gain. Neural gain affects how strongly population activity responds to changes in input, while E/I balance describes how the synergy between excitatory and inhibitory neurons helps regulate population responsiveness. Thus changes in gain shift E/I balance (Chance et al. 2002; Haider et al. 2006; Atallah et al. 2012).

It should be noted that increasing stimulus contrast generally increases the magnitude of visually evoked neural responses (Albrecht and Hamilton 1982; Heeger 1992; Ray and Maunsell 2011). However, this is not a problem here because the correlations we found between neural gain and ephaptic strength were not based on increasing contrast. Note that we considered correlations over electrodes for the same contrast level –not across levels.

Also, ephaptic coupling strength increased with contrast –which could be due to increased magnitude of neural responses –but not SNR. Had we assessed interactions using conventional Granger causality (GC) based on time-series analysis, we would have expected stronger GC during periods of increased neural activity, owing to the improved signal-to-noise ratio (SNR). However, our analysis focused on instantaneous interactions. Because electric field effects propagate thousands of time faster than synaptic activity, these interactions are not constrained by the synaptic and axonal conduction delays captured by conventional GC analysis.

All in all, our work constitutes a first step toward addressing neural gain control via ephaptic interactions. It quantifies the relationship between endogenous electric fields and neural activity. By relating ephaptic coupling strength to neural gain, we showed that electric fields can provide controlled access to population level mechanisms that are crucial for regulating brain dynamics and could be useful in restoring brain function in mental health diseases and disorders.

## Data Availability

No new data were generated during this study.

## Acknowledgements

The author is grateful to Professor Supratim Ray for providing the data reanalysed in this study, supplying tools for their visualisation, and offering insightful discussions and valuable comments. OpenAI ChatGPT was used during manuscript preparation to assist with literature review, data visualization and statistical analyses. The author critically reviewed and independently verified the scientific content and references used in the final manuscript. ChatGPT was not treated as an author and did not determine the scientific conclusions. All scientific arguments, interpretations, and conclusions are the responsibility of the author.

## Supplementary Figures

**Figure S1.**
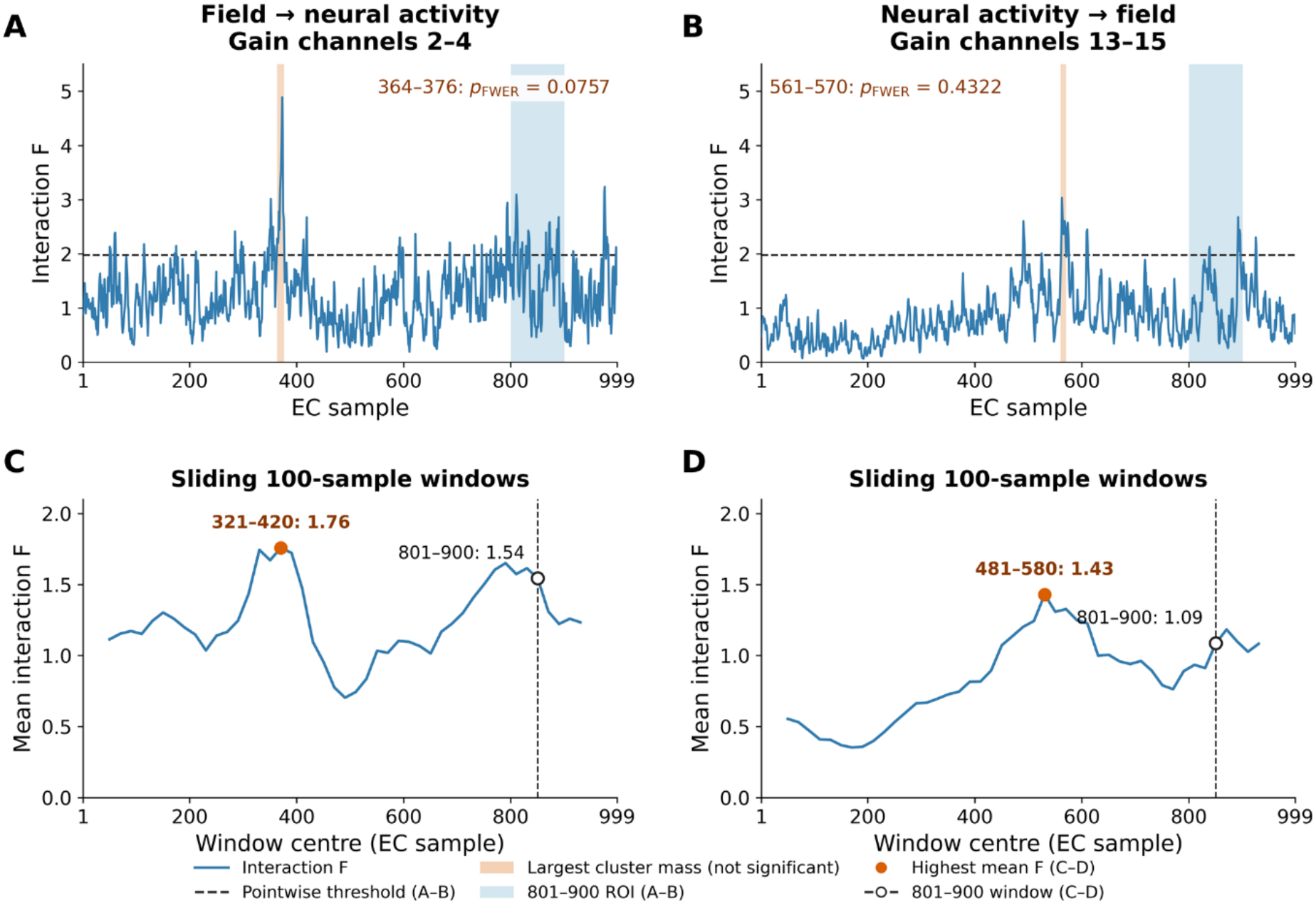
Temporal generalisability of gain–EC interactions. **A–B.** Gain × Contrast interaction F-statistics across all 999 retained EC samples for the field-to-neural activity and neural activity-to-field directions, retaining the direction-specific gain-channel ROIs (2–4 and 13–15, respectively). Blue shading denotes the common temporal ROI (801–900); orange shading denotes the temporal cluster with the largest cluster mass, with p-values corrected across the full epoch. The dashed horizontal line denotes the pointwise cluster-forming threshold. **C–D.** Descriptive mean interaction F-statistics within overlapping 100-sample windows advanced in 20-sample steps. Orange markers identify the windows with the highest mean F-statistic; open markers and vertical dashed lines denote the original 801–900 ROI.

**Figure S2.**
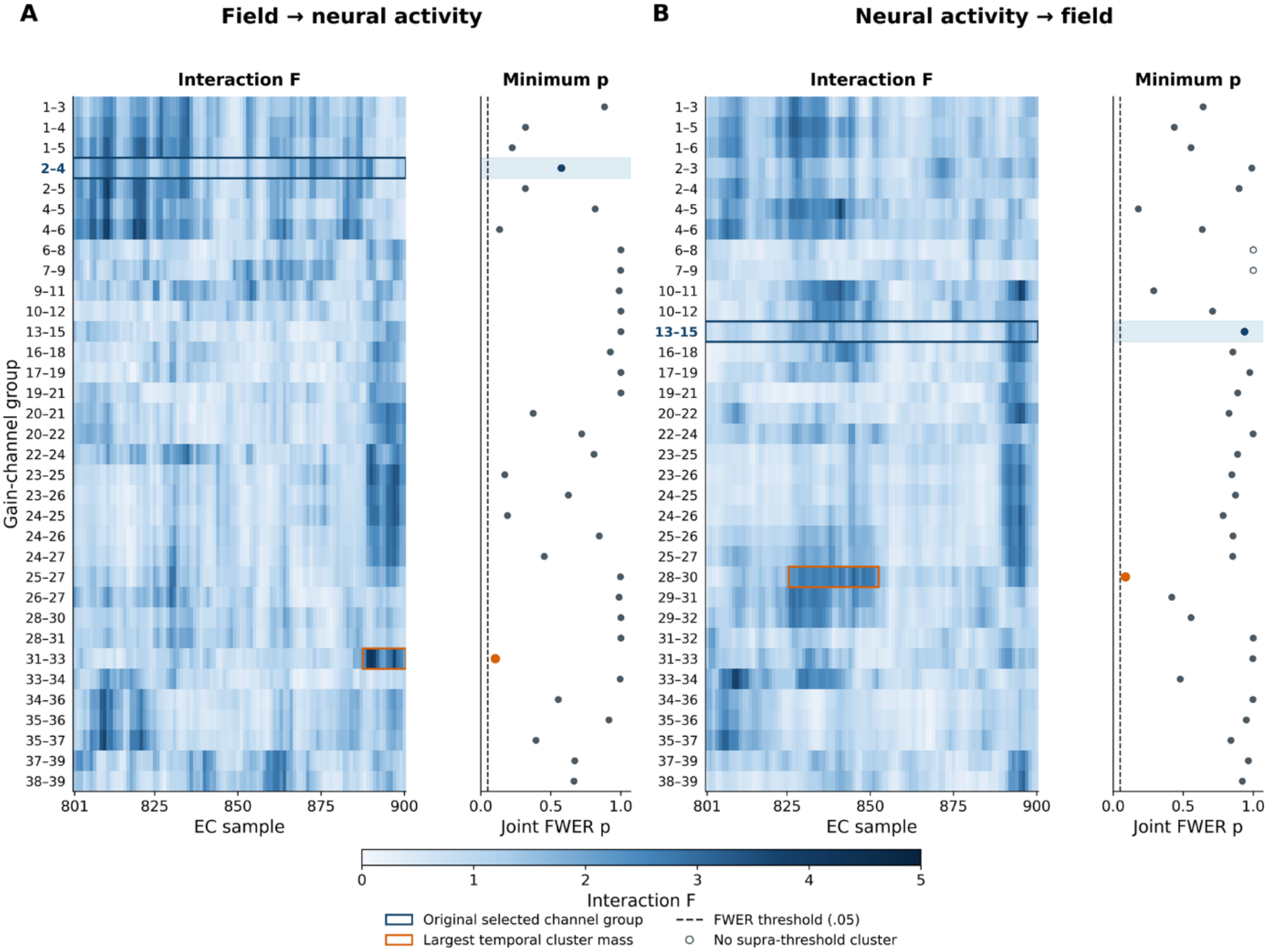
Spatial generalisability of gain–EC interactions. **A–B.** Pointwise Gain × Contrast interaction F-statistics across EC samples 801–900 for 34 candidate gain-channel configurations per EC direction. Blue rectangles and highlighted rows identify the original direction-specific spatial ROIs (channels 2–4 and 13–15). Orange rectangles and markers denote the temporal clusters with the largest cluster mass in each direction. Adjacent dot plots show the minimum cluster-level p-value for each spatial configuration, corrected jointly across temporal clusters and channel groups using 10,000 permutations. Open circles plotted at 1 indicate configurations without supra-threshold temporal clusters. The vertical dashed line denotes the FWER significance threshold (.05).

